# Soft corals consistently outcompete hard corals in direct benthic interactions on Indonesian reefs

**DOI:** 10.64898/2026.12.14.773901

**Authors:** Molly R. Blyth, Adeline Sulungbudi, Medy Ompi, Peter Schupp, Sven Rohde, Robert A. Bara, Daisy M. Makapedua, Marco Segre Reinach, Nicola L. Foster, Miriam Reverter

**Affiliations:** School of Biological and Marine Sciences, University of Plymouth, Plymouth, UK; Faculty of Fisheries and Marine Science, Sam Ratulangi University, Manado, Indonesia; Institute of Chemistry and Biology of the Marine Environment, University of Oldenburg, Germany; Coral Eye, Marine Outpost, Bangka Island, North Sulawesi, Indonesia

**Keywords:** Octocorallia, competitive interactions, overgrowth, benthic shifts, allelopathy, benthic interactions

## Abstract

Changing environmental conditions are altering both the relative abundance of benthic reef species and outcomes of competitive interactions, consequentially altering community dynamics. Soft corals are becoming increasingly dominant, resulting in potential shifts towards soft coral-dominated reefs. Here, we assess both the occurrence and outcomes of competitive interactions between six locally abundant soft corals (*Capnella imbricata, Conglomeratusclera coerulea, Sarcophyton* spp., *Sclerophytum* spp., *Lobophytum* spp. and *Xenia* spp.) and hard corals along transects across eleven sites around Bangka and Bunaken islands in North Sulawesi, Indonesia. For every target soft coral colony found within 1 m of the transect we recorded the genera, the substrate they were growing on, and whether they are interacting with hard coral. If interacting with hard coral, we recorded the hard coral genera, the interaction outcome (i.e. stand-off or overgrowth, and the overgrowth winner/loser), and whether there was any visible damage to the hard or soft coral. Photographed quadrats were used to calculate the percentage benthic cover along the transects. Manly’s Resource Selection Ratios and Bonferoni-corrected intervals were used to assess microhabitat selectivity, soft coral interaction selectivity and the damage inflicted by soft corals on hard corals. An overgrowth index was calculated to assess the extent of overgrowth for each hard and soft coral genus. Soft corals preferred to attach to non-living substrata, avoiding hard coral substrata as a habitat. However, overall soft corals displayed a preference for interacting with hard corals, particularly with *Favites*, and inflicted damage in proportion to interaction frequency. Stand-offs (i.e. no clear winner or loser) were the most common interaction outcome. When overgrowth occurred, soft corals consistently overgrew hard corals (96.8%), revealing a clear competitive hierarchy. *Sclerophytum* had the highest overgrowth index amongst soft corals, showing overarching competitive dominance. Branching hard corals were less frequently overgrown and experienced fewer interactions and less damage than massive or encrusting corals. Increasing abundance of soft corals may cause further declines in hard coral health, reinforcing soft coral dominance, potentially leading to the competitive replacement of hard corals.

**Graphical Abstract:** 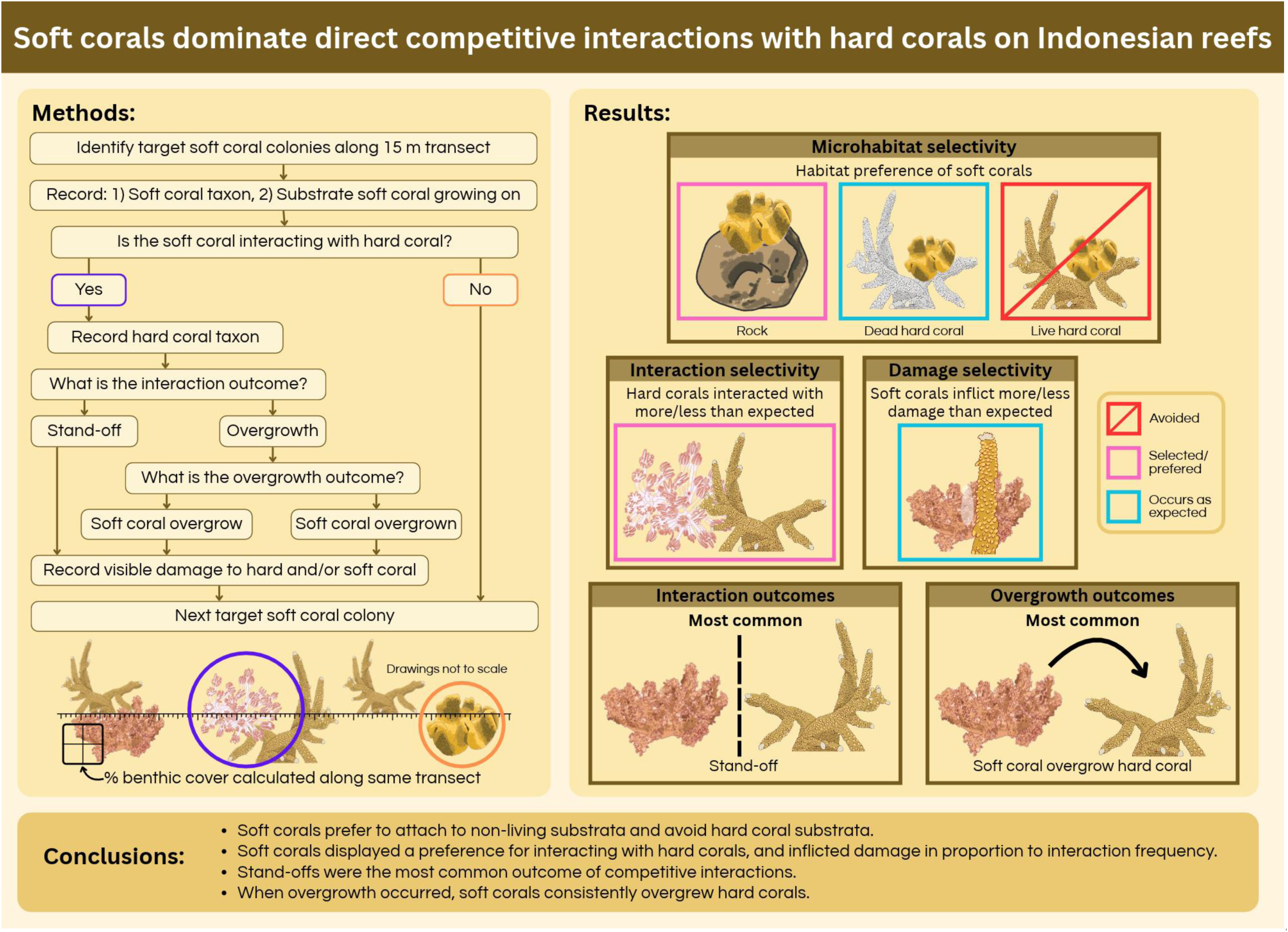

**Highlights:**

- This study investigates the outcomes of natural interactions between hard and soft corals.
- Soft corals are competitively dominant over hard corals.
- Hard coral susceptibility varied between branching and massive morphology.
- Soft coral competitive dominance varied between genera.

## 1. Introduction

Competition amongst sessile organisms is a major component of coral reef ecosystem function [1] and is becoming increasingly important as anthropogenic disturbances cause shifts in benthic dominance towards differing benthic alternative states, such as algae, sponges, soft corals and ascidians [2]. Space on the reef is often a limiting resource [3], therefore competitive interactions between benthic organisms frequently occur naturally. Benthic competition shapes community dynamics through impacting recruitment, growth, and even inducing mortality of sessile reef organisms [1]. Therefore, physical interactions amongst sessile species have the capacity to directly influence their fitness and survival [3]. Outcomes of competitive interactions can be complex, as they are not only influenced by each individual species’ competitive potential, but also by a wide variety of environmental factors, including irradiance, nutrient levels, and water currents [1]. Many sessile organisms have evolved mechanisms to improve their outcomes in competitive interactions [1]. Some species developed mechanisms to outcompete neighbouring species by facilitating rapid colonisation of available space [4], while others developed chemical and physical defensive mechanisms to defend their space [3]. The outcomes of these physical interactions ultimately determine the community structure of the reef benthos [1]. However, changing environmental conditions may be altering the balance between benthic species, and favouring the proliferation of opportunistic, more resistant organisms [5].

Hard corals (mostly Scleractinia), the primary framework-building organisms of coral reefs, have severely declined in the last 70 years [6] as a result of changing environmental conditions. Due to the dynamic nature of coral reef ecosystems, declines in hard coral cover have allowed opportunistic organisms, such as algae, sponges or soft corals, to proliferate and dominate the reef benthos [5]. This has increased the frequency of competitive interactions between hard corals and alternative benthic species [3], potentially altering their outcomes, as novel environmental conditions can enhance or reduce species competitive performance, leading to competitive replacement [5]. Disturbance and competition can act synergistically to shape benthic reef communities [7]. Whilst soft corals (Octocorallia) form abundant and diverse assemblages on many coral reefs globally and are amongst the most common sessile invertebrate macrofauna on shallow coral reefs [8], there is growing evidence that in some cases, some soft corals can proliferate and dominate the benthos, forming soft coral-dominated communities [2,9,10]. Soft corals have not only been observed to be increasing in abundance across the Indo-Pacific (e.g. Indonesia [10,11] and Vietnam [12]), but there is increasing evidence that Octocorallia soft corals are invading and dominating reefs globally, including the Caribbean [9,13], the Atlantic [14], and the Mediterranean Sea [15]. In addition, some soft corals also appear more resilient to environmental stressors than hard corals, such as increased sea surface temperatures [16], ocean acidification [17], storm damage [18], and pollution, elevated nutrient levels and sedimentation [19,20]. This resistance may be contributing to the success of soft corals in dominating reefs where hard corals are declining.

Soft corals have developed several mechanisms to facilitate colonisation of available space on the reef and competition with neighbouring species. Species within the *Xeniidae, Sarcophytidae* and *Nephtheidae* families display high growth rates, fast asexual propagation, high fecundity and high regeneration [21], allowing them to quickly colonise available space. Some soft corals such as *Xenia macropisculata* have even been found to actively move post-settlement, to occupy newly available space, or to overgrow nearby living hard coral colonies [22]. Soft corals are also known for their highly allelopathic qualities [23] used for defence against predation [24] and competition for space [21]. These chemicals can cause tissue damage and inhibit recruitment in hard corals [21,25], therefore reinforcing soft coral persistence. Further evidence indicates that soft corals may indirectly harm hard corals through shading, abrasion or altering light and flow regimes [11,26]. Hard corals, too, have evolved various defensive mechanisms to avoid or win competitive interactions. Several hard corals use specialised tentacles, such as mesenterial filaments or sweeper tentacles, to deter competitors by damaging neighbouring tissue [3]. Further studies have indicated that some hard corals may also excrete toxins in the water to reduce encroachment by coral competitors during larval settlement and afterwards [27]. Some relatively fast-growing hard corals, such as branching corals, can outcompete slower-growing neighbours through overgrowth or avoid competition through upward or retreat growth [1]. These opposing tactics indicate that the competitive mechanism utilised may be dependent on the species of hard and soft coral species involved. Understanding the mechanisms and outcomes of these competitive interactions is crucial to anticipate the community structure of emerging reefs [5].

Here, we use ecological surveys to assess both the occurrence and outcomes of competitive interactions between hard and soft corals in North Sulawesi, Indonesia, where soft coral-dominated reefs are found to be the most common alternative reef type [2,10]. The aims of this study were 1) to determine the capacity of six locally abundant soft corals (*Capnella imbricata, Conglomeratusclera coerulea, Sarcophyton* spp., *Sclerophytum* spp., *Lobophytum* spp. and *Xenia* spp.) to overgrow and damage hard corals, and 2) determine whether some hard coral genera are more sensitive to soft coral overgrowth and damage. The following specific questions are addressed: (1) How does the frequency of soft coral abundance and hard-soft coral interactions vary with abiotic and biotic benthic cover? (2) Do soft corals have a preference for a particular substratum? (3) Do soft corals interact with some hard coral species more than others? (4) Do soft corals inflict more damage to hard coral than expected? And (5) Do soft corals dominate competitive interactions with hard corals, and are some soft corals more aggressive at overgrowing and inflicting damage than others?

## 2. Materials and Methods

### 2.1. Study area and sampling design

Sampling was undertaken during September 2023 and 2024, across eleven reef sites located in Bunaken National Park and Bangka Island (S1). At each site, 15 m transects were deployed in triplicate parallel to the coast. Along each transect, 0.5 x 0.5 m quadrats were placed every 0.5 m, alternating transect side, and photographed using an Olympus TG camera. Percentage benthic cover was calculated using the CPCe (Coral Point Count with Excel extensions) software [28]. Thirty random points were overlayed on each quadrat and the substratum beneath each point was recorded to determine percentage benthic cover of the following categories: dead coral, hard coral, soft coral, sponge, algae, ascidian, other living, crustose coralline algae, abiotic, or unknown when the substratum category could not be determined. Taxa were identified to the lowest taxonomic level possible, i.e. hard coral genera, soft coral genera and sponge morphology (S2). Abiotic substrate was separated into three categories: sand, rubble and bare rock.

Interaction surveys were conducted along the same transects. Colonies of target soft corals (*Xenia* spp., *Conglomeratusclera coerulea*, *Capnella imbricata*, *Sarcophyton* spp., *Sclerophytum* spp. and *Lobophytum* spp., chosen based on their local abundance [10,11]), found 1 m either side of the transect were studied. For each soft coral colony, we recorded the substrate they were growing on, their diameter, and whether they were interacting with hard coral, if so which hard coral genera. We counted all the interactions that a soft coral colony had with different colonies of hard coral, but if the soft coral interacted with the same hard coral colony in different areas, this was counted only as one interaction. Contact interactions were identified whenever borders of the target soft coral were in contact with a hard coral (< 5 mm). Each interaction was classified as either “stand-off” or “overgrowth”. An interaction was declared a stand-off when there was no evidence of overgrowth from any interacting partner. Interactions were declared as overgrowth when there was clear evidence of the border of one organism overgrowing or covering the other, with the individual that extended its tissue over the other being recorded as the “winner”. Damage was recorded when there was evidence of clear visual damage at the interaction front on either the hard or soft coral. Damage was further classified as: “bleached coral” (i.e. bleached tissue), “necrosis” (i.e. dead tissue/bare skeleton), or “polyp retraction” (soft coral only). We acknowledge that we are sampling a dynamic ecosystem, thus this method represents a ‘snapshot’ of interactions in time.

### 2.2. Data analysis

All statistical analyses were performed in R (version 4.5.0 [29]). To assess whether the abundance of soft coral varied with benthic cover a Generalised Linear Mixed Effects Model (GLMM), with family lognormal, was conducted. Soft coral cover was the response variable, and the model was repeated with different benthic categories (cover of live hard coral, dead hard coral, algae, and abiotic substrate) included as explanatory variables and island, site and transect as random effects. Model selection was based on comparing the Akaike Information Criterion (AIC) to identify the best fitted model (S3). After model selection, only site was included as random effect in all models (S3). The residuals were tested with Shapiro-Wilk test for normality and the DHARMA package; no deviations from the assumptions of goodness of fit, deviance, residual uniformity, overdispersion and zero-inflation were detected. For each model, fixed effects (benthic cover) were tested using Type II Wald χ^2^ ANOVA and likelihood ratio tests (drop1).

To assess whether the frequency of interactions between hard and soft coral varied with alternate benthic cover a GLMM was also conducted, but with family Gamma and log-transformed interaction frequency as the response variable following Shapiro-Wilk normality tests. The model was repeated with the same benthic categories as before, with the addition of soft coral cover and the random effects of island, site and transect. The best fitted model for each category was chosen following the process described above, with island included as a random effect for the abiotic cover model, whilst models for hard coral, dead coral, soft coral and algae cover did not retain any random effect following model selection (S4). No deviations from the assumptions of goodness of fit, deviance, residual uniformity, overdispersion and zero-inflation were detected when tested using the DHARMA package. For each model, fixed effects were tested using Type II Wald χ^2^ ANOVA and likelihood ratio tests (drop1). For dead coral cover, DHARMa residual vs. predicted plots displayed a hump shape, so two models were selected, a linear and a quadratic (polynomial) explanatory variable. The quadratic model provided a substantially better fit and was therefore retained (S5). To characterise the nature of this relationship, marginal trends (emtrends) and predicted interaction frequencies (emmeans) were estimated across the observed range of dead coral cover using the emmeans package.

To determine the degree of substrate selectivity, Manly’s resource selection ratios were calculated [30] following the type II design sampling protocol as outlined by Thomas and Taylor [31]. Habitat preference of soft coral colonies was analysed at population level, using the percentage cover of different substrata (i.e. hard coral) as a measure of substratum availability. Use by each soft coral genera were measured by noting the substratum a colony was growing on (hard coral, dead coral, rock, sand or rubble). Each soft coral colony was assigned to only one substratum category, so all categories were mutually exclusive. Selection ratios (*wi*) were calculated using the equation:

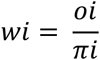

Here, *oi* is the proportion of used resource units in category *i* and *πi* is the proportion of available resource units in category *i*. Bonferroni-corrected confidence intervals were subsequently estimated for each selection ratio with the equation:

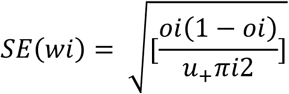

with *u*_+_ as the total number of used resource units. Selection ratios greater than 1 (± 95% CI) indicate that soft corals use that substratum more than expected and ratios lower than 1 indicate that the substratum is used less than expected whenever 95% CI do not overlap with 1. An overlap of the selection ration or 95% CI with 1 suggests that the substratum was used in accordance with its abundance [32]. Manly’s selection ratios were calculated using the adehabitatHS package [33] using both the wides I and wides II function. Wides I compared pooled habitat use across all soft coral genera against each substratum category, testing for population-level selection. Wides II extended this by treating each genus as a replicate, testing (1) whether soft corals differed in their habitat use, and (2) whether overall habitat selection differed from availability. The wides I analysis was repeated separately for each soft coral genus, to assess habitat selectivity for different soft coral genera.

To determine the degree of interaction selectivity (i.e. whether soft corals equally interacted with all hard coral genera), Manly’s index were again calculated using Manly’s selection ratios and Bonferroni-corrected confidence intervals. In this, interaction frequency was compared with the percentage cover of the coinciding hard coral genera (i.e. *Acropora*) as a measure of substratum availability. To assess whether soft corals inflict more damage to hard corals than expected, Manly’s selection ratios and Bonferroni-corrected confidence intervals were calculated. The frequency of damage inflicted to hard coral genera was compared to the proportional frequency of soft coral interactions with those genera. For both analyses, four hard coral genera were chosen based on the most commonly interacting with soft corals on the reef (*Acropora, Favites, Goniastrea* and *Porites,* Results: 3.3. Soft coral interaction selectivity), as well as a category combing all remaining hard coral genera. *Porites* was split into two morphologies: branching and massive/encrusting, to assess whether soft corals interact with a preferred morphology. These hard coral genera were categorised as stress-tolerant, competitive, weedy or generalist based upon their life history traits (S6) using the Coral Trait Database.

To determine whether soft corals are equal or dominant competitors, the outcomes of hard/soft coral interactions (stand-off, soft coral wins, hard coral wins) were assessed using Fisher’s exact tests with Monte Carlo simulation. Fisher’s exact tests were used, opposed to Chi-square test, as many soft corals never lost an interaction, therefore the expected values in the Chi-square contingency table were not appropriate for this test (i.e. < 5) [34]. To further assess competitive dominance, exact binomial tests were conducted to determine whether the proportion of soft corals winning (overgrowing) and losing (overgrown) differed from an expected 1:1 ratio. This analysis was repeated with each of the four most commonly interacting hard corals, including the two *Porites* morphologies, and with each of the six soft coral genera, to evaluate whether overgrowing or being overgrown depended on the species involved in the interaction. Finally, the extent of overgrowth of each soft and hard coral genera observed in contact interactions was evaluated by calculating a species-specific overgrowth index, as outlined by Engel and Pawlick [35]. The overgrowth index (*OI*) for each genus were calculated using the equation:

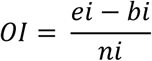

where *ei* is the number of outcomes in which individual *i* win (overgrowing), *bi* is the number of outcomes in which individual *i* loses (overgrown), and *ni* is the total number of interactions involving category *i* (including stand-offs). An overgrowth index of 1 indicates an individual that always overgrows the other, an index of −1 indicates an individual that is always overgrown by the other, and an index of 0 indicates equal or mixed interaction outcomes.

## 3. Results

### 3.1. Frequency of interactions across different benthic compositions

We recorded the occurrence of 576 soft coral colonies, of which *Lobophytum spp.* (55%), *Sclerophytum spp.* (15%), and *C. coerulea* (12%) were the most abundant, and 793 interactions with hard corals. Overall, benthic communities were dominated by hard corals (43%), followed by abiotic substrate (22%), dead coral (17%) and soft corals (9%). Hard coral communities were mostly dominated by *Acropora* (21%), *Porites* branching (25%), and *Porites* massive (14%). Hard coral cover was a significant negative predictor of soft coral cover (χ^2^ = 6.78, df = 1, p = 0.009; slope = −1.96 ± 0.75 SE; Figure 1), with site included as a random effect (σ = 0.44). None of the remaining benthic categories (dead coral, algae, abiotic) had a significant effect on soft coral cover (S7). Abiotic cover was a significant negative predictor of hard/soft coral interactions (χ^2^ = 5.56, df = 1, p = 0.018; slope = 0.28, ± 0.09 SE; Figure 2a), with island included as a random effect (σ = 0.44). Dead coral cover shows a significant quadratic relationship with hard-soft coral interaction frequency with island included as a random effect (χ^2^ = 15.17, df = 2, p < 0.001), displaying a hump-shaped relationship (Figure 2b). None of the remaining benthic categories (soft coral, hard coral, algae) had a significant effect on interaction frequency, despite a visual increasing trend (S8). Soft coral cover was a marginally non-significant predictor of hard/soft coral interactions (p = 0.065; S9). However, these data must be interpreted with caution as soft coral cover may not be mutually exclusive from the measures of other benthic cover.

**Fig. 1.**
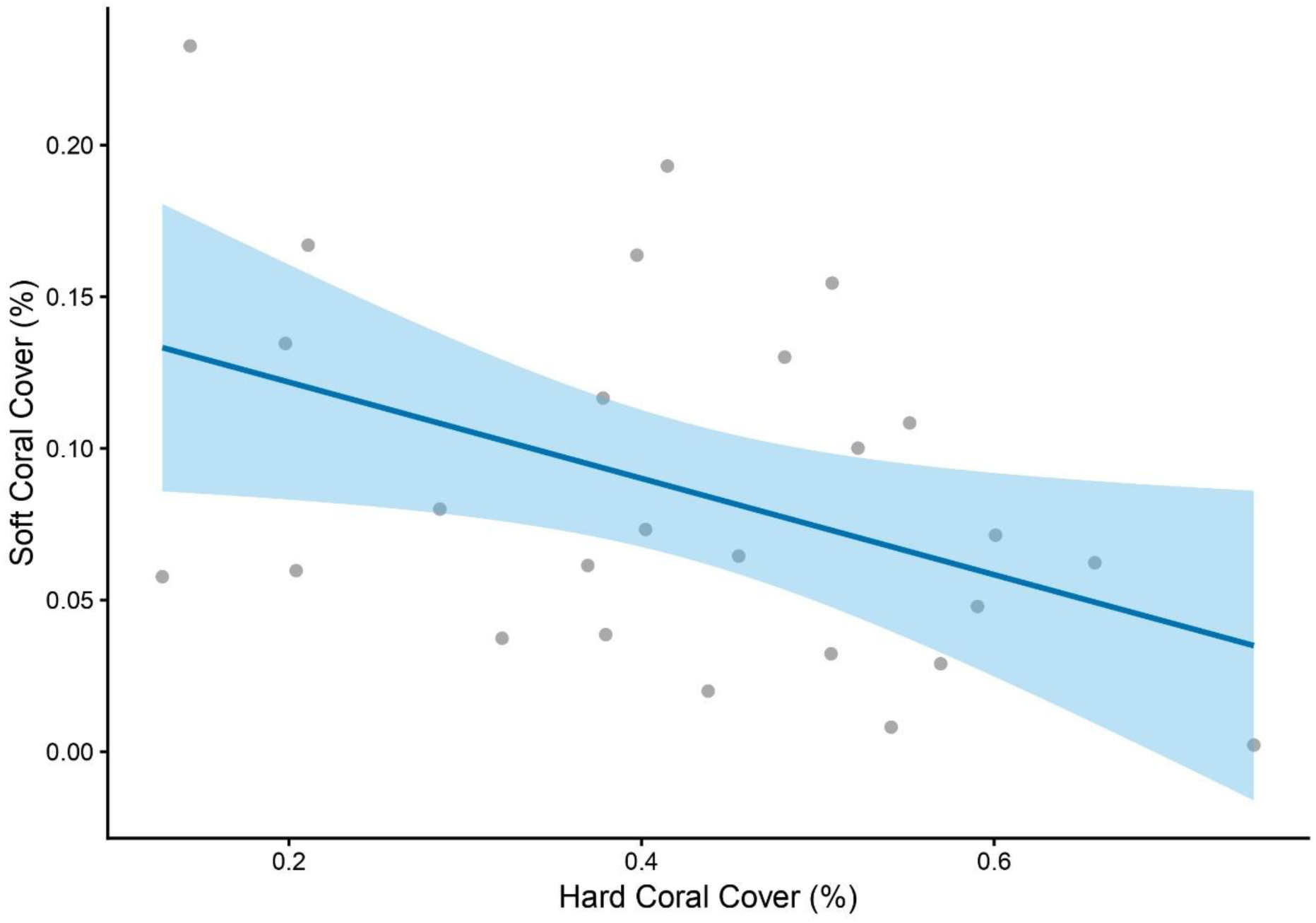
Relationship between hard coral cover and soft coral cover across transects and sites. Grey points show raw values. The blue line and shaded band show the fitted relationship (χ^2^ = 6.78, df = 1, p = 0.009) and 95% confidence interval from a Generalised Linear Mixed Effects Model (lognormal family) with site included as a random effect.

**Fig. 2.**
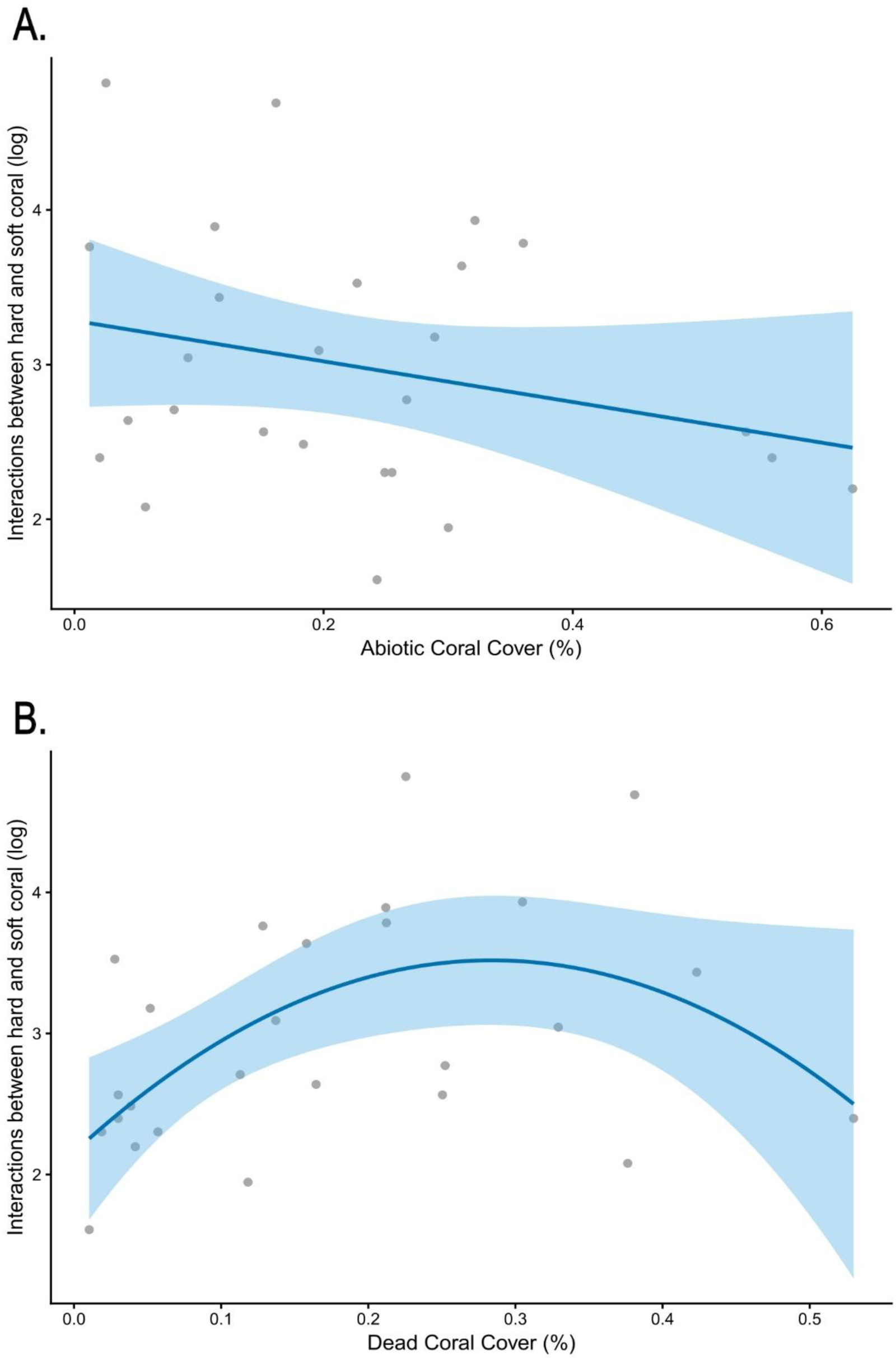
Relationship between hard and soft coral interaction freqeuency and A) abiotic cover, and B) dead coral cover, across transects and sites. Grey points show raw values. The blue line and shaded band show the fitted and 95% confidence interval from a Generalised Linear Mixed Effects Model (Gamma family) with island included as a random effect for abiotic cover model only.

### 3.2. Microhabitat selectivity

Most soft corals were found on rock (46%), followed by dead coral (29%), hard coral (18%), rubble (6%), and sand (1%). Soft corals do not use the habitat in proportion to its availability (χ^2^ = 622.34, df = 30, p < 0.001; Figure 3a), with the benthos being dominated by hard corals (43%), and combined abiotic substrate accounting for only 22% of the benthos. Each soft coral significantly differs in their individual patterns of habitat use (χ^2^ = 51.56, df = 25, p < 0.005; Figure 3b). Manly’s selection ratios showed that rock is the preferred benthic substrata for all soft coral genera, being used in a greater proportion than expected based on its availability (*wi*_All_ = 5.088, CI = 4.467-5.708; Figure 3b), with dead coral substrata is being used in accordance with its abundance (*wi*_All_ = 0.877, CI = 0.729-1.025), except by *Xenia* spp., which seems to avoid it (*wi* = 0.646, CI = 0.332-0.960). Soft corals avoided hard coral, sand and coral rubble (*wi*_All_ = 0.422, CI = 0.324-0.521; *wi*_All_ = 0.237, CI = −0.041-0.515; *wi*_All_ = 0.672, CI = 0.386-0.958, respectively), with some soft corals (*C. imbricata, C. coerulea, Lobophytum* spp., *Sarcophyton* spp.) avoiding sand altogether (Figure 3b).

**Fig. 3.**
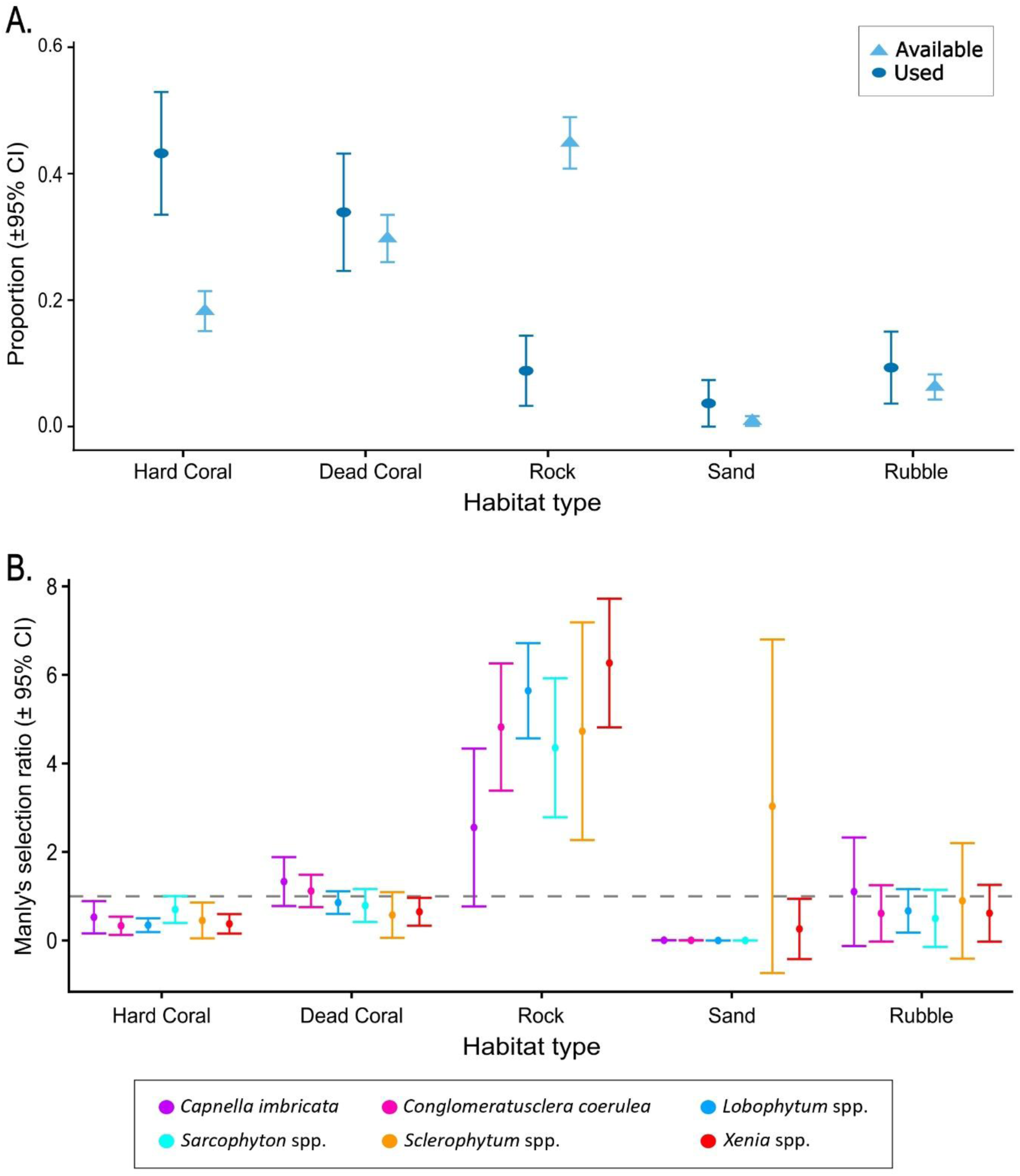
Manly’s resource selection ratios for habitat selection by soft corals. A) Available (triangle) = available substrate cover and Used (circle) = substratum used. B) Manly’s ratio and Bonferroni-corrected confidence intervals for each soft coral across substratum. Grey dashed line indicates a Manly’s ratio of 1.0. Selection ratios greater than 1 (± 95% CI) indicate that soft corals use that substratum more than expected and ratios lower than 1 indicate that the substratum is used less than expected whenever 95% CI do not overlap with 1. An overlap of the selection ration or 95% CI with 1 suggests that the substratum was used in accordance with its abundance.

### 3.3. Soft coral interaction selectivity

Overall soft corals do not interact with hard corals in proportion to their availability (χ^2^ = 1735.70, df = 36, p < 0.001; Figure 4a). Different soft corals interact significantly differently with each hard coral genera (χ^2^ = 192.55, df = 30, p < 0.001; Figure 4b). Manly’s selection ratios showed that all soft corals prefer to interact with *Favites* (*wi*_All_ = 10.157, CI = 7.836-12.479), followed by *Acropora* (*wi*_All_ = 1.460, CI = 1.101-1.819), *Goniastrea* (*wi*_All_ = 3.210, CI = 2.157-4.263), *Porites* massive (*wi*_All_ = 1.832, CI = 1.330-2.334) and the remaining hard corals (*wi*_All_ = 3.119, CI = 2.773-3.466) (Figure 4b). Generally, soft corals interact with *Porites* branching in accordance with its abundance (*wi* = 0.989, CI = 0.719-1.261), with *Sarcophyton* spp., *Xenia* spp. and *C. coerulea* interacting less than expected based on its availability (*wi* = 0.416, CI = −0.073-0.898; *wi* = 0.330, CI = −0.106-0.767; *wi* = 0.231, CI = −0.123-0.586, respectively). *Xenia* spp. was also found to avoid interacting with *Porites* massive (*wi* = 0.302, CI = −0.268-0.872), while *C. imbricata* did not interact with *Goniastrea* (Figure 4b).

**Fig. 4.**
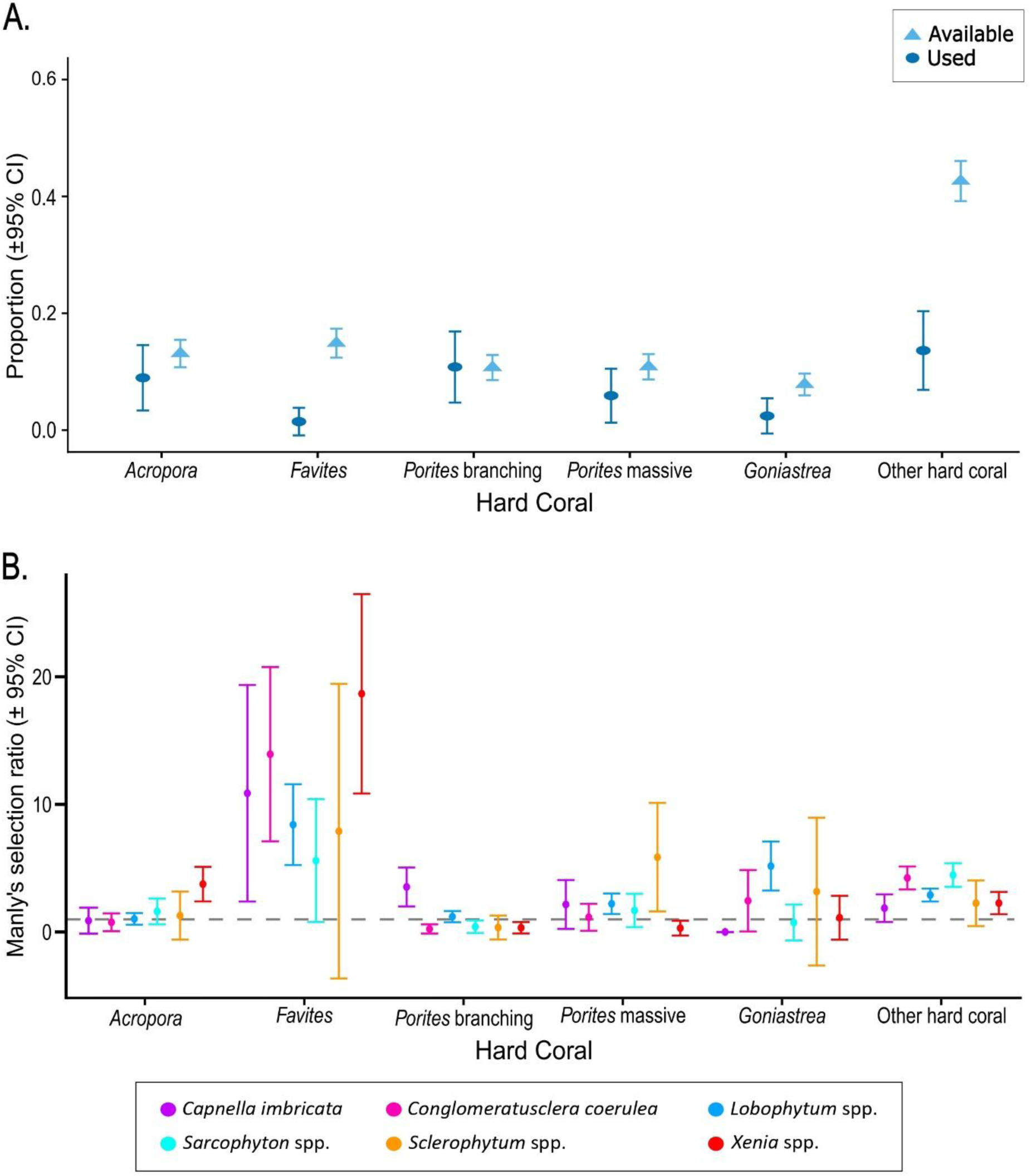
Manly’s resource selection ratios for interaction preference. A) Available (triangle) = available cover of hard coral and Used (circle) = number of interactions with hard coral. B) Manly’s ratio and Bonferroni-corrected confidence intervals for each hard and soft coral. Grey dashed line indicates a Manly’s ratio of 1.0. Selection ratios greater than 1 (± 95% CI) indicate that soft corals use that substratum more than expected and ratios lower than 1 indicate that the substratum is used less than expected whenever 95% CI do not overlap with 1. An overlap of the selection ration or 95% CI with 1 suggests that the substratum was used in accordance with its abundance.

### 3.4. Damage inflicted by soft corals on hard corals

Out of the 793 interactions between hard and soft corals, 15% resulted in damage to the hard coral (116 interactions). Soft corals do not inflict damage to the hard corals in proportion to the overall number of interactions (χ^2^ = 74.93, df = 30, p < 0.001; Figure 5a). The extent of damage inflicted by different soft corals varies among hard coral genera (χ^2^ = 52.40, df = 25, p < 0.005; Figure 5b). Manly’s selection ratios showed that all soft corals inflict less damage than expected on *Favites* (*wi*_All_ = 0.564, CI = 0.170-0.959) and *Porites* branching (*wi*_All_ = 0.494, CI = 0.046-0.943) (Figure 5b). Soft corals inflict damage to *Acropora* (*wi*_All_ = 0.714, CI = 0.234-1.193), *Goniastrea* (*wi*_All_ = 0.788, CI = 0.116-1.460), *Porites* massive (*wi*_All_ = 1.710, CI = 0.940-2.480) and the remaining hard corals (*wi*_All_ = 1.227, CI = 0.976-1.479) in accordance with their abundance. *Sclerophytum* inflicted more damage than expected to *Porites* massive (*wi* = 2.101, CI = 1.078-3.124). *Lobophytum* and *Xenia* both inflicted more damage than expected to the remaining hard coral genera (*wi* = 1.377, CI = 1.023-1.730; *wi* = 2.696, CI = 1.397-3.995, respectively).

**Fig. 5.**
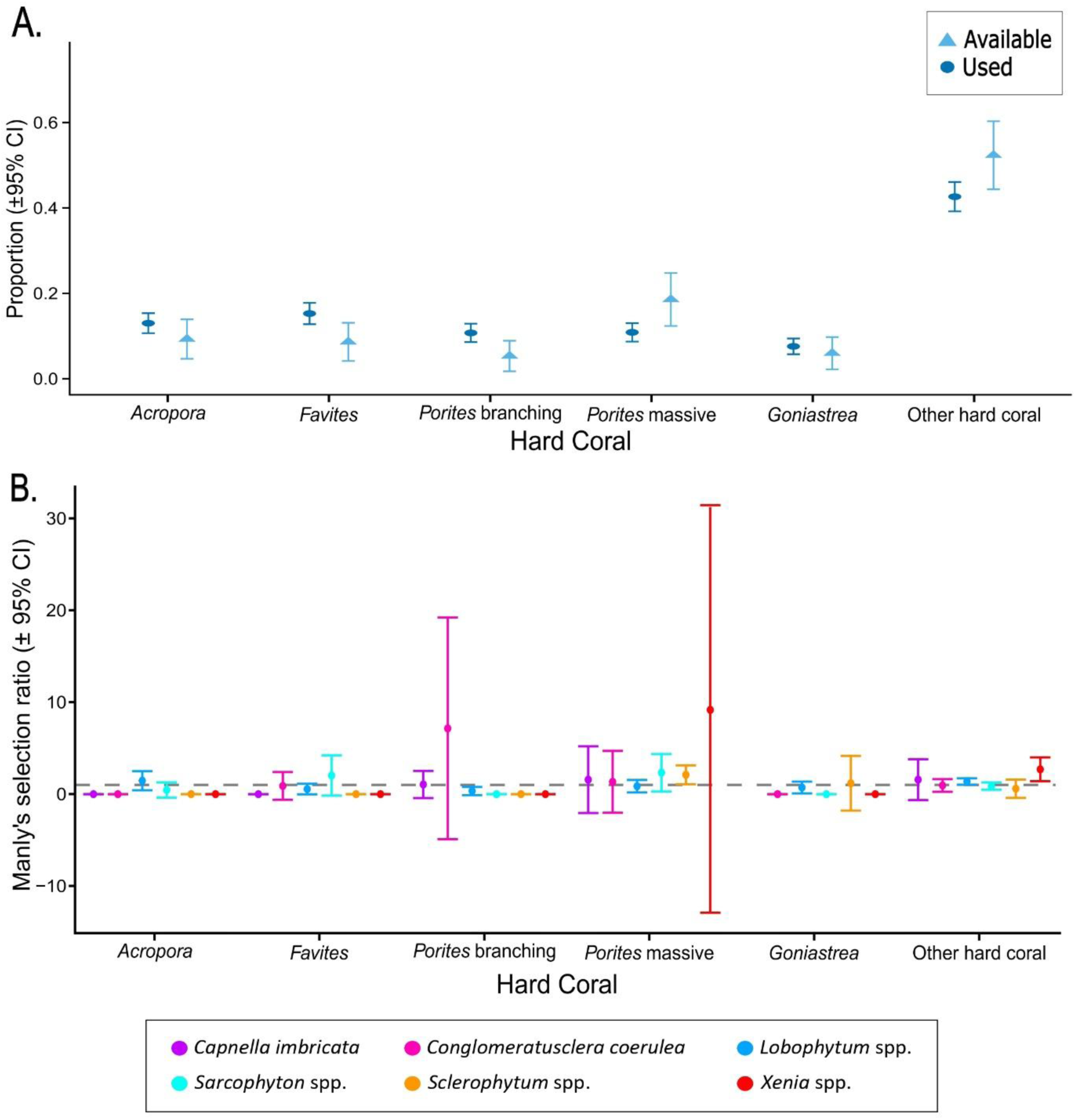
Manly’s resource selection ratios for damage inflicted by soft corals during interactions. A) Available (triangle) = number of interactions and Used (circle) = number of interactions inflicting damage. B) Manly’s ratio and Bonferroni-corrected confidence intervals for each hard and soft coral. Grey dashed line indicates a Manly’s ratio of 1.0. Selection ratios greater than 1 (± 95% CI) indicate that soft corals use that substratum more than expected and ratios lower than 1 indicate that the substratum is used less than expected whenever 95% CI do not overlap with 1. An overlap of the selection ration or 95% CI with 1 suggests that the substratum was used in accordance with its abundance.

### 3.5. Competitive potential of soft and hard corals

Out of all recorded interactions between hard and soft corals (793; Table 1), standoffs were the most frequent outcome (56%), followed by soft coral wins (42%), with soft coral losses rarely observed (<2%; Figure 6). *C. imbricata* and *Sclerophytum* spp. never lost an interaction with hard corals. The frequency of outcomes (i.e. stand-off, soft coral win or soft coral loss) varied significantly among hard coral genera for all soft corals combined (p < 0.0001), as well as for *C. imbricata* (p < 0.001), *C. coerulea* (p < 0.05), *Lobophytum* spp. (p < 0.001) and *Sarcophyton* spp. (p < 0.0001; Table 1; Figure 6).

**Fig. 6.**
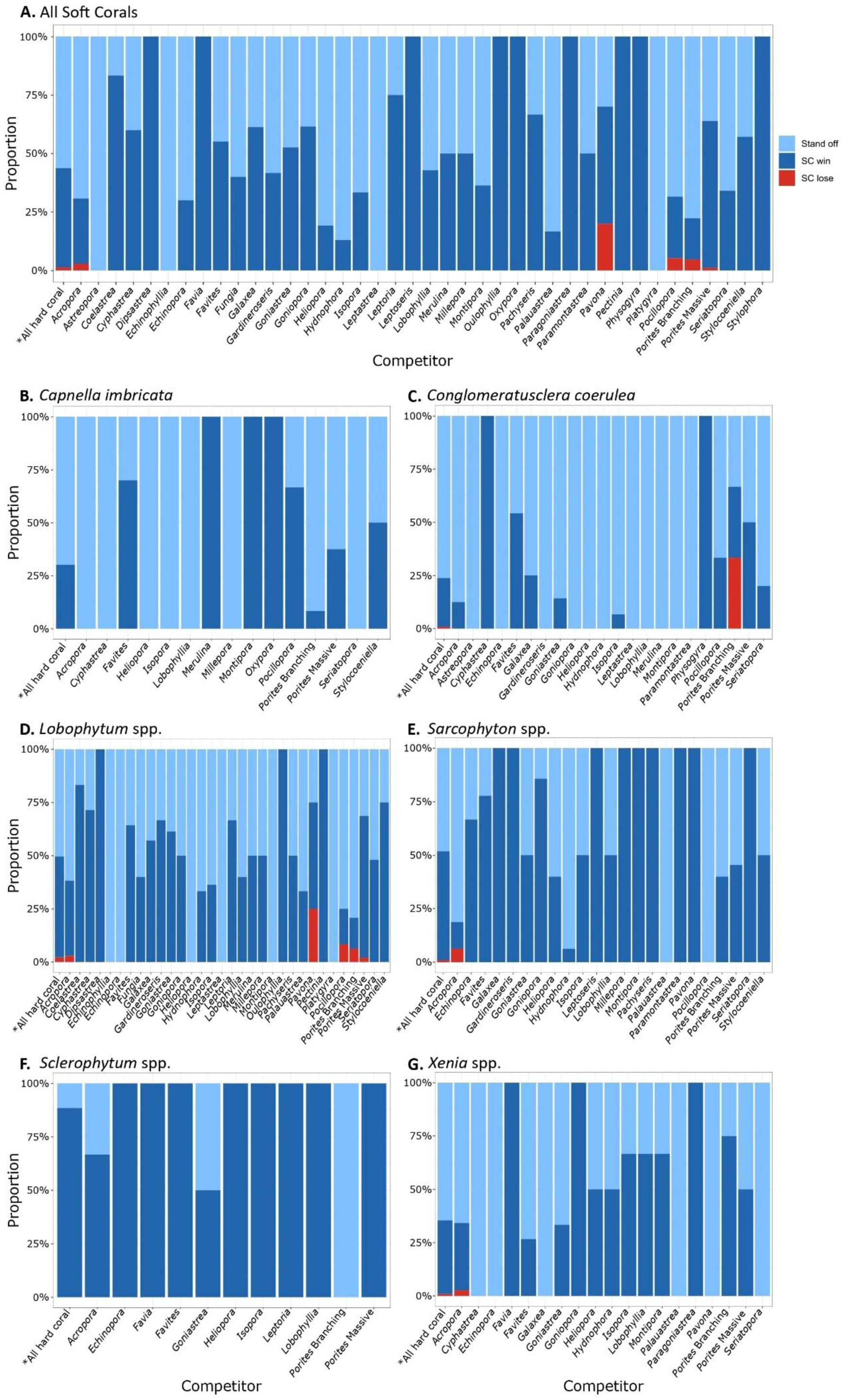
Percentage of each interaction outcomes (standoff, soft coral win, or soft coral lose) for each interacting hard corals across A) All soft coral, b) *Capnella imbricata*, c) *Conglomeratusclera coerulea*, D) *Lobophytum* spp., E) *Sarcophyton* spp., F) *Sclerophytum* spp., G) *Xenia* spp.

**Table 1:** Fisher’s exact test with Monte Carlo simulation (10,000 replicates) p-values for each soft coral genera and all soft corals combined. And outcomes of hard/soft coral interactions and the total number of observed.

|  | Fisher’s Exact Test | Interaction Outcomes |  |  |  |
|  | *p-value* | Stand-off | Soft coral win | Soft coral loss | Total interactions |
|---|---|---|---|---|---|
| All soft coral | 9.999e-05 | 446 | 336 | 11 | 793 |
| *Capnella imbricata* | 0.0024 | 44 | 19 | 0 | 63 |
| *Conglomeratusclera corerulea* | 0.0198 | 90 | 27 | 1 | 118 |
| *Lobophytum* spp. | 0.0004 | 185 | 174 | 8 | 367 |
| *Sarcophyton* spp. | 0.0002 | 53 | 56 | 1 | 110 |
| *Sclerophytum* spp. | 0.2440 | 3 | 23 | 0 | 26 |
| *Xenia* spp. | 0.3183 | 71 | 38 | 1 | 110 |

The proportion of soft coral winning (overgrowing) and losing (being overgrown) interactions with hard corals differed from an expected 1:1 ratio for each hard/soft coral genera combination (Figure 7; S10). Overall soft corals had a 96.8% probability of winning an interaction with all hard corals (p < 0.0001). Each individual soft coral genera had >95% probability of winning an interaction with all hard corals (p < 0.0001; Figure 7a). Combined, soft corals have a high probability of winning interactions against *Acropora* (90.6%, p < 0.0001), *Favites* (100%, p < 0.0001) and *Goniastrea* (100%, p < 0.0001; Figure 7b). When comparing the *Porites* morphologies, soft corals have a higher probability of winning more interactions against *Porites* massive (98.2%, p < 0.0001) than *Porites* branching (78.9%, p < 0.05; Figure 7b).

**Fig. 7.**
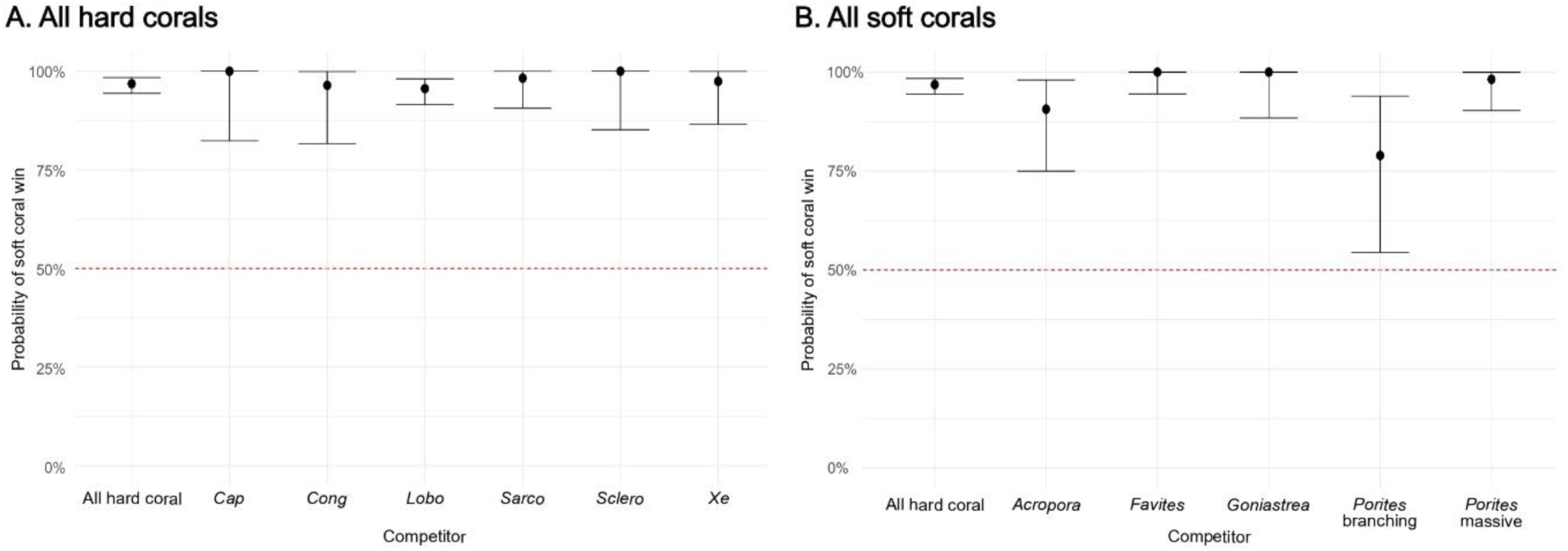
Probability of soft coral winning an interaction with hard corals. A) Each soft coral against all hard corals, B) All soft corals against each hard coral. Abbreviations include *Cap*: *Capnella imbricata*, *Cong*: *Conglomeratusclera coerulea*, *Lobo*: *Lobophytum* spp., *Sarco*: *Sarcophyton* spp., *Sc*: *Sclerophytum* spp., *Xe*: *Xenia* spp.

Soft corals consistently dominated competitive interactions with positive overgrowth index (*OI*) scores, whilst hard corals were predominantly overgrown, with negative *OI* scores (Figure 8). *Sclerophytum* spp. shows overarching competitive dominance with the highest *OI* score among all soft corals studied (*OI* = 0.885). Whilst still having a positive *OI* score and consistently overgrowing hard corals, *C. coerulea* had the lowest *OI* score amongst soft corals (*OI* = 0.218), closely followed by *Xenia* (*OI* = 0.280). Multiple hard coral genera (including *Dipsastrea, Favia, Leptoseris, Oulophyllia, Oxypora, Pectinia, Physogyra, Stylophora*) had *OI* scores of −1.00, indicating that in every observed hard/soft coral interaction these genera were overgrown. When interacting with soft corals, four hard coral genera (*Astreopora, Echinophyllia, Leptastrea, Platygyra*) showed equal or mixed outcomes (i.e. stand-off as the only outcome or being overgrown equally to overgrowing) (*OI* = 0.000). Overgrowth indices showed that *Porites* massive (*OI* = −0.616) was overgrown more frequently than *Porites* branching (*OI* = −0.129; Figure 8).

**Fig. 8.**
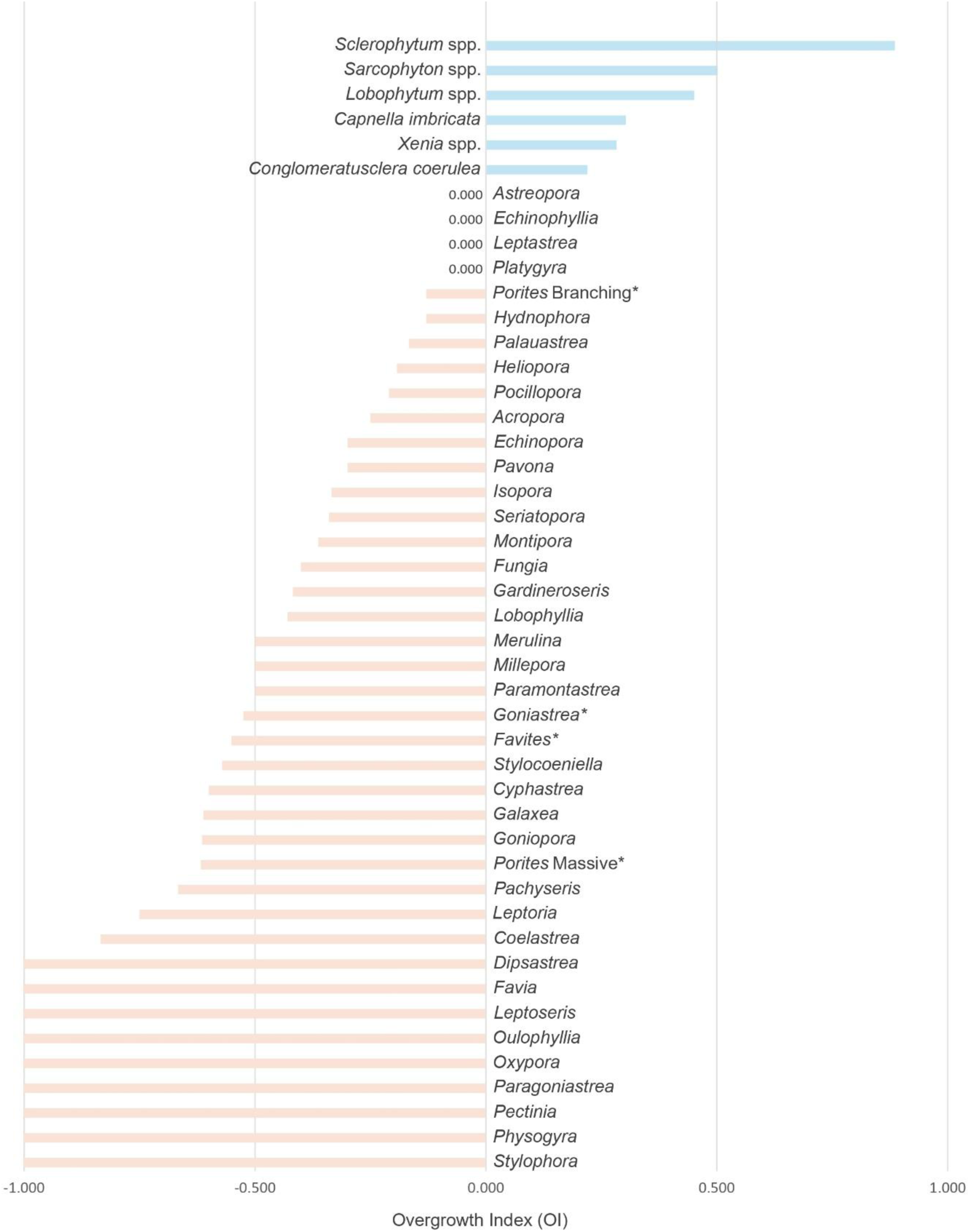
Overgrowth indices for soft coral (blue) and hard coral (pink). * indicate hard coral genera selected for individual analysis.

## 4. Discussion

Coral reef benthic community structure, in the absence of stressors, is primarily driven by competition for space [3]. However, changing environmental conditions are reshaping benthic communities, both by directly altering the abundances of different organisms (e.g. decrease of some groups through mortality or increase through vacant space colonisation) and by indirectly modifying the performance and competitive abilities of the remaining organisms [5]. Soft corals are becoming increasingly dominant on coral reefs across the world [2,13,14,15], with the potential to lead to soft coral-dominated communities. Here, we assessed both the occurrence and outcomes of natural competitive interactions between hard and soft corals on reefs in North Sulawesi, Indonesia. Our results highlight the competitive dominance of soft corals through consistently winning direct contact interactions with hard corals (i.e. soft coral overgrowing hard coral).

We found a negative relationship between hard coral cover and soft coral abundance, potentially suggesting competitive exclusion or mutual inhibition. Where hard coral cover is high, available substrate for soft coral settlement may be reduced, potentially as a result of the physico-chemical environment of hard coral substrata being less favourable for soft coral larval recruitment [36]. The negative association observed here also indicates that where hard coral cover is low, the conditions are more favourable for soft coral proliferation. This suggests that the abundance of soft corals is driven by their competitive dynamics with live hard coral, and that they opportunistically use available space following hard coral declines, for example, post-disturbance [19,22,37].

Abiotic substrate was significantly negatively related to hard and soft coral interactions, which probably stems from having fewer hard and soft coral colonies and being spatially segregated, therefore reducing the probability of contact between colony boundaries. Neither hard nor soft coral significantly predicted interaction frequency, yet both displayed a positive trend, indicating that with increasing hard or soft coral cover, interactions between the two benthic organisms may become more likely. Whilst Grillo et al. [3] indicated that benthic interactions are mediated by the abundance of a species, Griffith [23] suggested that individuals may have a level of choice in interactions rather than purely chance of abundance. Our results support the latter hypothesis and are further reinforced by the hump-shaped relationship between interaction frequency and dead coral cover. One possible explanation is that dead coral cover acts as a proxy for hard coral mortality resulting from hard and soft coral interactions. However, because hard coral mortality can arise from multiple causes, including destructive fishing and thermal stress, this mechanism alone is unlikely to explain the observed pattern. Alternatively, intermediate dead coral cover may represent a transitional degradation state in which hard and soft corals co-occur across the benthos, increasing opportunities for interaction. Following disturbance, declining hard coral cover may create substrate that can be colonised by opportunistic soft corals, leading to greater spatial overlap and more frequent interactions. As degradation progresses and hard coral cover becomes increasingly scarce, interaction frequency would be expected to decline due to the reduced availability of hard coral colonies. Conversely, where dead coral cover is low, healthy hard coral communities may limit soft coral proliferation, resulting in fewer interactions. Overall, these results suggest that interactions between hard and soft corals are not simply a product of co-occurrence but are mediated by the spatial and structural context of reef benthic communities.

Habitat selection analyses revealed a consistent pattern across almost all soft coral species, showing a strong preference for non-living substrata, specifically rock, and avoidance of living substratum (i.e. hard coral). This finding has important implications for understanding how soft corals establish and proliferate on the reef. Habitat choice for many sessile organisms is dictated by the larval phase [38]. For soft corals, larval settlement is species specific [36], depending upon individual reproductive strategy or larval behaviour [39]. The strong preference for rock likely reflects both the structural stability it provides, and the potential presence of settlement cues, particularly from crustose coralline algae (CCA), which are known to induce larval metamorphosis and settlement in multiple soft coral taxa [36,40]. The avoidance of live hard coral is consistent with González-Murcia et al. [32], which found that sponges similarly avoided biological substrata, limiting interactions with established benthic organisms. Settling on live hard coral tissue may expose newly settled soft coral polyps to unfavourable conditions, including mesenterial filaments or allelopathic compounds [3,27]. Therefore, avoidance of hard coral substrata may represent an adaptive strategy to settle on non-living substrata before expanding into contact with hard coral colonies. Previous studies have reported evidence of active movement by soft corals, enabling individuals to climb and settle on live hard coral colonies (e.g. *Xenia macropisclata* [22] and *Nephthea brassica* [24]; also observed in Ompi et al. [11]). Whilst the broad pattern of rock preference and hard coral avoidance was consistent across all soft coral genera, there was species-level variation in habitat use. *Capnella* was the only soft coral to instead use rock substrate in accordance with its abundance, *Sclerophytum* to select sand as a substratum, and *Xenia* to actively avoid dead coral. Species-specific variation may indicate that soft coral genera occupy distinct ecological niches on the reef. All soft coral taxa (*C. imbricata, C. coerulea, Sarcophyton* spp., *Sclerophytum* spp., *Lobophytum* spp. and *Xenia* spp.) selected rubble in accordance with its abundance. Soft corals are known to establish themselves as early colonisers following reef disturbance events (e.g. destructive fishing [41]), with some species being able to stabilise rubble fields, potentially enabling hard corals to recolonise. However, other research shows that the ability of soft corals to outcompete other taxa and dominate large areas may offset the benefits they provide through rubble stabilisation [42]. Not only do several soft corals display high growth and regeneration rates [21], but some also possess allelopathic qualities [23], which inhibit hard coral recruitment [21,25]. Therefore, proliferation of soft corals on rubble areas may not only bind the substrate but also make them uninhabitable by hard corals [42], inhibiting hard coral recovery.

All soft corals displayed a distinct preference for interacting with hard corals, which also varied with hard coral species. *Favites* was the most disproportionally selected interaction partner, far exceeding that of other genera, followed by *Goniastrea* and *Porites* massive. The pronounced preference for *Favites, Goniastrea* and *Porites* massive as interaction partners may be interpreted through their stress-tolerant life history strategy. Stress-tolerant corals are stable, long-lived structures on reefs [43] with slow growth rates and massive compact morphologies [44], even found to display a degree of resistance to thermal stress [45] often dominating highly disturbed reefs [43]. Such slow growth and compact structures may make stress-tolerant corals more accessible neighbours for encroaching soft corals. In contrast, competitive life history strategists, like *Acropora*, are typically fast-growing, creating complex three-dimensional structures [44], which soft corals may struggle to outgrow, therefore preferring to interact with slow-growing corals. Soft corals selected to interact with *Acropora,* but this preference was weaker in comparison to the stress-tolerant genera. Branching *Porites* was the only hard coral genera which some soft corals (*C. coerulea, Sarcophyton* spp. and *Xenia* spp.) actively avoided interacting with, potentially reflecting its weedy life history strategy. Weedy corals are known opportunistic organisms that are often better survivors than non-weedy coral, allowing them to colonise disturbed environments [44]. These traits may then be potentially beneficial for assisting branching *Porites* in avoiding interactions with soft corals.

Stand-offs were the most common interaction outcome, followed by soft coral wins (i.e. soft coral overgrowing hard coral); whilst soft coral losses were rare. Despite often not having a clear winner, stand-offs are still physiologically costly for competitors [32], and the dynamic nature of competitive interactions suggest that stand-offs may represent temporary equilibria or involve the early stages of overgrowth, which may lead to soft coral winning. Alternatively, observed stand-offs may provide evidence for competitive coexistence between hard and soft corals, with individuals reaching a mutually determined boundary. When directly assessing wins vs losses, we revealed a clear competitive dominance of soft corals winning almost all interactions. Overgrowth indices further revealed a competitive hierarchy, in which soft corals consistently scored positive values, indicating that they are dominant competitors, whilst hard corals scored predominantly negative values, indicating that they are largely subordinate. *Sclerophytum* spp. had the highest overgrowth score amongst soft coral genera, indicating near-total competitive dominance, further aligning with the known competitive capabilities of *Sclerophytum* spp. [11,25]. Several hard coral genera were overgrown in every observed interaction, further establishing a clear competitive hierarchy. Branching *Porites* and *Acropora* had higher overgrowth scores and lower loss rates than those with massive or encrusting morphologies (i.e. massive *Porites*, *Goniastrea* and *Favites*), indicating greater competitive resistance to soft coral overgrowth. Previous research suggests that hard corals with complex surfaces (i.e. branching) have a greater competitive advantage in perimeter interactions than smoother or patchier corals (i.e. massive) [46]. Whilst massive corals appear more resistant to physical disturbances [45], slow growth rates result in susceptibility to soft coral overgrowth and potentially slow recovery from soft coral inflicted damage, like seen following disease outbreaks [47]. It is therefore difficult to generalise about the susceptibility of all hard corals, or the dominance of all soft corals in outcompeting hard corals.

Patterns of damage inflicted during interactions diverged from that of soft coral interaction preferences. Soft corals inflicted less damage than expected to *Favites*, despite being the most frequently interacted with genus. *Favites* may utilise defensive strategies to prevent damage from the soft coral (e.g. specialised tentacles; [3]). Alternatively, as a stress-tolerant coral, *Favites* may be more adept to deal with harsh conditions [44] like soft coral allelopathy, which are suspectedly utilised in direct competitive interactions [11,21]. Soft corals inflicted less damage than expected on *Porites* branching, aligning with previous interaction avoidance, further reflecting its weedy life history strategy [44]. For the remaining hard coral genera, soft corals inflicted damage in accordance with interaction frequency, despite strong interaction preferences. Furthermore, many specific soft coral genera did not inflict damage to hard coral at all. Several factors could explain this observation. Firstly, a previous study found that some soft corals appear to retain allelopathic toxins during interactions with hard corals, whilst others released them [21], thus indicating that soft corals may withhold allelopathic mechanisms during some interactions, potentially to reduce energetic costs. Instead, only utilising allelopathic and deterrent chemicals when necessary, such as in interactions with other soft corals [23] or in stagnant interactions, like stand-offs. Alternatively, some damage may not be visible. Soft corals may be using allelopathy as a deterrence mechanism to limit hard coral growth, therefore allowing the soft coral to win space in the interaction without clear indications of damage. *Xenia* inflicted visible damage only on *Porites* massive, despite distinct interaction preferences for *Acropora* and *Favites*, far exceeding that of other soft corals, despite the known highly allelopathic qualities of *Xenia* species [48]. In contrast, *Sclerophytum* spp. strongly selected to interact and inflict damage on *Porites* massive, reflecting the wide range of deterrent and allelopathic chemicals *Sclerophytum* produces [25]. This highlights how different soft corals may display similar or contrasting chemical defences and life history strategies.

Soft corals in this study were studied in hard coral-dominated reefs, not soft coral-dominated reefs, which have also been reported in the area [10]. However, we demonstrate that even in hard coral-dominated reefs, the soft coral species studied display competitive dominance, and may therefore undermine hard coral resilience and suppress recovery through competitive overgrowth, which could further reduce hard coral cover and enabling opportunistic soft coral to proliferate, resulting in a positive feedback loop and potentially leading to transition to a soft coral-dominated reef. Such shifts may have broader ecosystem consequences, particularly loss in benthic diversity and consequentially structural complexity, which may further impact coral reef function and dynamics, particularly for associated fish species composition and behaviour [20]. Long-term monitoring is needed to disentangle potential ecosystem dynamics to assess potential shifts towards soft coral-dominated reefs and the subsequent broader implications on ecosystem diversity and functioning.

This study set out to assess the occurrence and outcomes of competitive interactions between hard and soft corals. Soft corals prefer to attach to non-living substrata and avoid hard coral substrata, a potential adaptive strategy to establish on low-risk substrate before expanding into contact with adjacent hard coral colonies. Overall, soft corals displayed a preference for interacting with hard corals, and inflicted damage in proportion to interaction frequency. Stand-offs were the most common outcome of competitive interactions, potentially representing a temporary equilibria or early stages of overgrowth, which may ultimately lead to soft corals winning the interaction. However, when overgrowth occurred, soft corals consistently overgrew hard corals, revealing a clear competitive hierarchy where soft corals are dominant competitors, whilst hard corals are largely subordinate. The extent of competitive dominance varied across hard and soft coral genera. Branching hard corals had lower loss rates and were interacted with and damaged less than massive or encrusting corals. These findings have broader implications as changing environmental conditions alter benthic composition, potentially leading to shifts in soft coral dominance. Increasing abundance of soft corals may cause further declines in hard coral health, reinforcing soft coral dominance, potentially leading to the competitive replacement of hard corals.

## Acknowledgements

We acknowledge the support provided by the School of Biological and Marine Sciences Expeditions, the Sam Ratulangi University logistic support in permitting, and the subsistence grant supplied by Coral Eye for M.B.

## STATEMENTS AND DECLARATIONS

### Declaration of generative AI and AI-assisted technologies in the manuscript preparation process

During the preparation of this work, the author(s) used Claude.ai for debugging code. The author(s) reviewed and edited the output as needed and take full responsibility for the content of the published article.

### Data Availability

Data are available from the corresponding authors upon request.

### Compliance with Ethical Standards

This research was carried out under research permit 616/SIP/IV/FR/7/2024 awarded to M.B. and 615/SIP/IV/FR/7/2024 to M.R and in accordance with the Letter of Agreement established between the University of Plymouth and Faculty of Fisheries and Marine Sciences, University of Sam Ratulangi.

### CRediT Authorship Contributions Statement

Molly R. Blyth: Conceptualisation, Methodology, Project Organisation, Investigation, Resources, Validation, Data Curation, Formal analysis, Writing – Original Draft, Writing – Review & Editing, Visualisation. Adeline Sulungbudi: Investigation, Writing – Review & Editing. Medy Ompi: Writing – Review & Editing. Peter Schupp: Investigation, Supervision, Writing – Review & Editing. Sven Rohde: Investigation, Supervision, Writing – Review & Editing. Robert A. Bara: Writing – Review & Editing. Daisy M. Makapedua: Writing – Review & Editing. Marco Segre: Resources, Supervision, Writing – Review & Editing. Nicola L. Foster: Supervision, Writing – Review & Editing. Miriam Reverter: Conceptualisation, Investigation, Project Organisation, Resources, Supervision, Writing – Review & Editing, Funding.

