## Supplementary Material for "Soft corals consistently outcompete hard corals in direct benthic interactions on Indonesian reefs"

Corresponding Author Information: molly.blyth@plymouth.ac.uk; miriam.reverter@plymouth.ac.uk

### Supplementary Material:

S1: Transect survey sites in Bunaken National Park and Bangka Island

| Year | Transect | Site (replicate) | Island | Latitude | Longitude |
|---|---|---|---|---|---|
| 2023 | 1 | Coral Eye Left Pier (1) | Bangka | 1.751111 | 125.1332 |
| | 2 | Coral Eye Left Pier (2) | Bangka | 1.751111 | 125.1332 |
| | 3 | Coral Eye Left Pier (3) | Bangka | 1.751111 | 125.1332 |
| | 4 | Coral Eye Right Pier (1) | Bangka | 1.752066 | 125.1324 |
| | 5 | Coral Eye Right Pier (2) | Bangka | 1.752066 | 125.1324 |
| | 6 | Coral Eye Right Pier (3) | Bangka | 1.752066 | 125.1324 |
| | 7 | Coral Eye Right Stones (1) | Bangka | 1.748756 | 125.1345 |
| | 8 | Coral Eye Right Stones (2) | Bangka | 1.748756 | 125.1345 |
| | 9 | Batu Mandi Right Bay (1) | Bangka | 1.68834 | 125.165 |
| | 10 | Batu Mandi Right Bay (2) | Bangka | 1.68834 | 125.165 |
| | 11 | Batu Mandi Right Bay (3) | Bangka | 1.68834 | 125.165 |
| | 12 | Likupang II (1) | Bunaken | 1.597484 | 124.7682 |
| | 13 | Likupang II (2) | Bunaken | 1.597484 | 124.7682 |
| | 14 | Likupang II (3) | Bunaken | 1.597484 | 124.7682 |
| | 15 | Mandolin (1) | Bunaken | 1.615167 | 124.7343 |
| | 16 | Mandolin (2) | Bunaken | 1.615167 | 124.7343 |
| | 17 | Mandolin (3) | Bunaken | 1.615167 | 124.7343 |
| 2024 | 18 | Timur I (1) | Bunaken | 1.6134 | 124.783 |
| | 19 | Timur I (2) | Bunaken | 1.6134 | 124.783 |
| | 20 | Timur II (1) | Bunaken | 1.607365 | 124.7823 |
| | 21 | Timur II (2) | Bunaken | 1.607365 | 124.7823 |
| | 22 | Panorama House Reef (1) | Bunaken | 1.612096 | 124.768581 |
| | 23 | Panorama House Reef (2) | Bunaken | 1.612096 | 124.768581 |
| | 24 | Panorama House Reef (3) | Bunaken | 1.612096 | 124.768581 |
| | 25 | Lekuan II (1) | Bunaken | 1.59675 | 124.763 |
| | 26 | Lekuan II (2) | Bunaken | 1.59675 | 124.763 |
| | 27 | Coral Eye (1) | Bangka | 1.748881 | 125.1337 |
| | 28 | Coral Eye (2) | Bangka | 1.748881 | 125.1337 |

S2: Taxonomic classification of reef benthos with abbreviations

| Category | Abrev. | Lowest Taxonomic Classification |
|---:|:---:|:---|
| *Hard coral* | SHC | Solitary hard coral |
| | Hel | *Heliopora* |
| | Hcot | Other HC |
| | Hcen | Other Encrusting HC |
| | Hcbr | Other Branching HC |
| | Tu | *Turbinaria* |
| | Pau | *Paulastrea* |
| | Sty | *Stylophora* |
| | Ser | *Seriatopora* |
| | Porm | *Porites* Massive |
| | Porbr | *Porites* Branching |
| | Poc | *Pocillopora* |
| | Pla | *Platygyra* |
| | Pe | *Pectinia* |
| | Pav | *Pavona* |
| | Pach | *Pachyseris* |
| | Oxy | *Oxypora* |
| | Myc | *Mycedium* |
| | Monte | *Montipora* Encrusting/Massive |
| | Montbr | *Montipora* Branching |
| | Me | *Merulina* |
| | Lob | *Lobophyllia* |
| | Lept | *Leptoseris* |
| | Lepto | *Leptoria* |
| | Lepta | *Leptastrea* |
| | Is | *Isopora* |
| | Hydnm | *Hydnophora* massive |
| | Hydnbr | *Hydnophora* Branching |
| | Goniop | *Goniopora* |
| | Gon | *Goniastrea* |
| | Gard | *Gardinoserosis* |
| | Gal | *Galaxea* |
| | Fa | *Favites* |
| | Echi | *Echinopora* |
| | Echy | *Echinophyllia* |
| | Dipl | *Diploastrea* |
| | Cyph | *Cyhpastrea* |
| | Cos | *Coscinarea* |
| | Cau | *Caulastrea* |
| | Astr | *Astreopora* |
| | Acr | *Acropora* |
| *Soft coral* | SF | Sea fan |
| | SCO | Other soft coral |
| | Con | *Conglomeratusclera* |
| | Ca | *Capnella* |
| | Lb | *Lobophytum* |
| | Xe | *Xeniidae* |
| | Sar | *Sarcophyton* |

| | | |
|---:|:---:|:---|
| | Si | *Sclerophytum* |
| *Ascidian* | ASS | Solitary ascidian |
| | ASC | Colonial ascidian |
| *Sponge* | Sppa | Papillate sponge |
| | SPM | Massive sponge |
| | Spgl | Globular sponge |
| | SPP | Peduncular sponge |
| | Spfl | Fleshy incrusting sponge |
| | SPE | Encrusting sponge |
| | Spfla | Flabellate sponge |
| | SPT | Tubular sponge |
| | Spbr | Branching sponge |
| | SPG | Giant sponge |
| *Algae* | Cyan | Cyanobacteria |
| | TA | Turf algae |
| | MA | Other Macroalgae |
| | Ha | Halimeda |
| *Other living* | H | Hydroid |
| | Co | Corallimorpharian |
| | Zo | Zoanthids |
| | AN | Anemone |
| | BRY | Bryozoan |
| | F | Foraminifera |
| | OTL | Other living |
| *Coralline algae (CA)* | CCA | Crustose Coralline Algae |
| *Dead coral* | DC | Dead coral |
| *Abiotic* | RB | Rubble |
| | SD | Sand |
| | RK | Bare rock |
| *Unknown* | UNK | Unknown |

S3: Generalised linear mixed effects model selection for assessing whether the frequency of soft coral abundance (sc_cover) varies with abiotic and biotic benthic cover

| | | | Hard coral | Dead coral | Algae | Abiotic |
|---|---|---|---|---|---|---|
| Model | Formula | df | AIC | | | |
| **Min2** | **sc_cover ~ benthic_cover * (1 \| site), family = lognormal()** | **4** | **-79.8** | -72.7 | -72.3 | -75.1 |
| Mod1 | sc_cover ~ benthic_cover + (1 \| island/site), family=lognormal() | 5 | -76.7 | -69.7 | -69.2 | -72.1 |
| Min1 | sc_cover ~ benthic _cover, family=lognormal() | 3 | -76.1 | -65.5 | -67.3 | -68.4 |
| Mod5 | sc_cover ~ benthic _cover + (1 \| island/site), dispformula= ~ benthic _cover, family=lognormal()) | 6 | -73.6 | -66.3 | -66.2 | -69.7 |
| Min3 | sc_cover ~ benthic _cover + (1 \| island), family=lognormal() | 4 | -73.2 | -63.9 | -64.5 | -65.6 |
| Mod3 | sc_cover ~ benthic _cover + (1 \| island/site), family=gaussian() | 5 | -70.0 | -65.8 | -65.1 | -66.7 |
| Mod2 | sc_cover ~ benthic _cover + (1 \| island/site), family=Gamma() | 5 | -69.2 | - | - | - |
| Mod4 | sc_cover ~ benthic _cover + (1 \| island/site), family=nbinom1() | 5 | 26.2 | 26.3 | - | - |

S4: Generalised linear mixed effects model selection for assessing how hard-soft coral interactions vary with abiotic and biotic benthic cover

| | | | Hard coral | Algae | Abiotic | Soft coral |
|---|---|---|---|---|---|---|
| Model | Formula | df | AIC | | | |
| **min1** | **log(interactions) ~ benthic_cover, family=Gamma()** | **3** | **67.6** | **67.4** | 66.0 | **64.9** |
| min3 | log(interactions) ~ benthic_cover + (1 \| island), family=Gamma() | 4 | 69.3 | 69.4 | **64.5** | 67.1 |
| min2 | log(interactions) ~ benthic _cover + (1 \| site), family=Gamma() | 4 | 70.4 | 70.2 | 68.3 | 67.7 |
| mod4 | log(interactions) ~ benthic _cover + (1 \| island/site), family=Gamma() | 5 | 72.4 | 72.5 | 67.6 | 70.2 |
| mod1 | log(interactions) ~ benthic _cover + (1 \| island/site), family=lognormal() | 5 | 72.6 | 72.9 | 69.5 | 71.7 |
| mod3 | log(interactions) ~ benthic _cover + (1 \| island/site), family=gaussian() | 5 | 74.5 | 74.5 | 69.1 | 72.2 |
| mod5 | log(interactions) ~ benthic _cover + (1 \| island/site), dispformula= ~ benthic _cover, family=Gamma() | 6 | 75.2 | 75.9 | 68.5 | 72.6 |
| mod2 | log(interactions) ~ benthic _cover + (1 \| island/site), family=nbinom1() | 5 | - | - | 95.1 | 94.8 |

S5: Generalised linear mixed effects model selection for assessing how hard-soft coral interactions vary with dead coral cover (dc_cover)

| Model | Formula | df | AIC |
|---|---|---|---|
| **min3** | **log(interactions) ~ poly(dc_cover, 2) + (1 \| island), family=Gamma()** | **5** | **60.2** |
| min1 | log(interactions) ~ poly(dc_cover, 2), family=Gamma() | 4 | 60.9 |
| min2 | log(interactions) ~ poly(dc_cover, 2) + (1 \| site), family=Gamma() | 5 | 62.7 |
| mod5 | log(interactions) ~ poly(dc_cover, 2) + (1 \| island/site), family=Gamma() | 6 | 63.7 |
| mod6 | log(interactions) ~ poly(dc_cover, 2) + (1 \| island/site), dispformula= ~ dc_cover, family=Gamma() | 7 | 67.4 |
| mod4 | log(interactions) ~ dc_cover + (1 \| island/site), family=Gamma() | 5 | 69.6 |
| mod1 | log(interactions) ~ dc_cover + (1 \| island/site), family=lognormal() | 5 | 71.1 |
| mod3 | log(interactions) ~ dc_cover + (1 \| island/site), family=gaussian() | 5 | 71.5 |
| mod2 | log(interactions) ~ dc_cover + (1 \| island/site), family=nbinom1() | 5 | 94.9 |

S6: Life history table of hard coral taxa, life history strategy retrieved from the Coral Traits Database (https://coraltraits.org), confirmed with Darling et al. (2012).

| Life History | Family | Genera | Morphology |
|---|---|---|---|
| Competitive | Acroporidae | *Acropora* | Branching |
| Stress-tolerant | Merulinidae | *Favites* | Massive/encrusting |
| Weedy | Poritidae | *Porites* | Branching |
| Stress-tolerant | Poritidae | *Porites* | Massive/encrusting |
| Stress-tolerant | Merulinidae | *Goniastrea* | Massive/encrusting |

S7: Generalised linear mixed effects model outputs and Type II Wald chisquare tests outputs for assessing how hard-soft coral interactions vary with abiotic and biotic benthic cover

| Data subset | Model selected | ANOVA | | | Parameter | Estimate | SE | z value |
|---|---|---|---|---|---|---|---|---|
| | | Chisq | df | Pr(Chisq) | | | | |
| Hard coral | sc_cover ~ hc_cover * (1 \| site), family = lognormal() | 6.776 | 1 | 0.009 | Intercept | -1.763*** | 0.298 | -5.916 |
| | | | | | hc_cover | -1.962** | 0.754 | -2.603 |
| Dead coral | sc_cover ~ dc_cover * (1 \| site), family = lognormal() | 0.494 | 1 | 0.482 | Intercept | -2.425*** | 0.232 | -10.44 |
| | | | | | dc_cover | -0.683 | 0.972 | -0.703 |
| Algae | sc_cover ~ algae_cover * (1 \| site), family = lognormal() | 0.018 | 1 | 0.894 | Intercept | -2.548*** | 0.243 | -10.47 |
| | | | | | algae_cover | 0.444 | 3.340 | 0.133 |
| Abiotic | sc_cover ~ abiotic_cover * (1 \| site), family = lognormal() | 3.337 | 1 | 0.0678 | Intercept | -2.853*** | 0.268 | -10.63 |
| | | | | | abiotic_cover | 1.300 | 0.712 | 1.827 |

Note: * $p < 0.05$; ** $p < 0.01$; *** $p < 0.001$

S8: Interaction frequency between hard and soft coral compared to A) hard coral cover, and B) soft coral cover, with confidence intervals

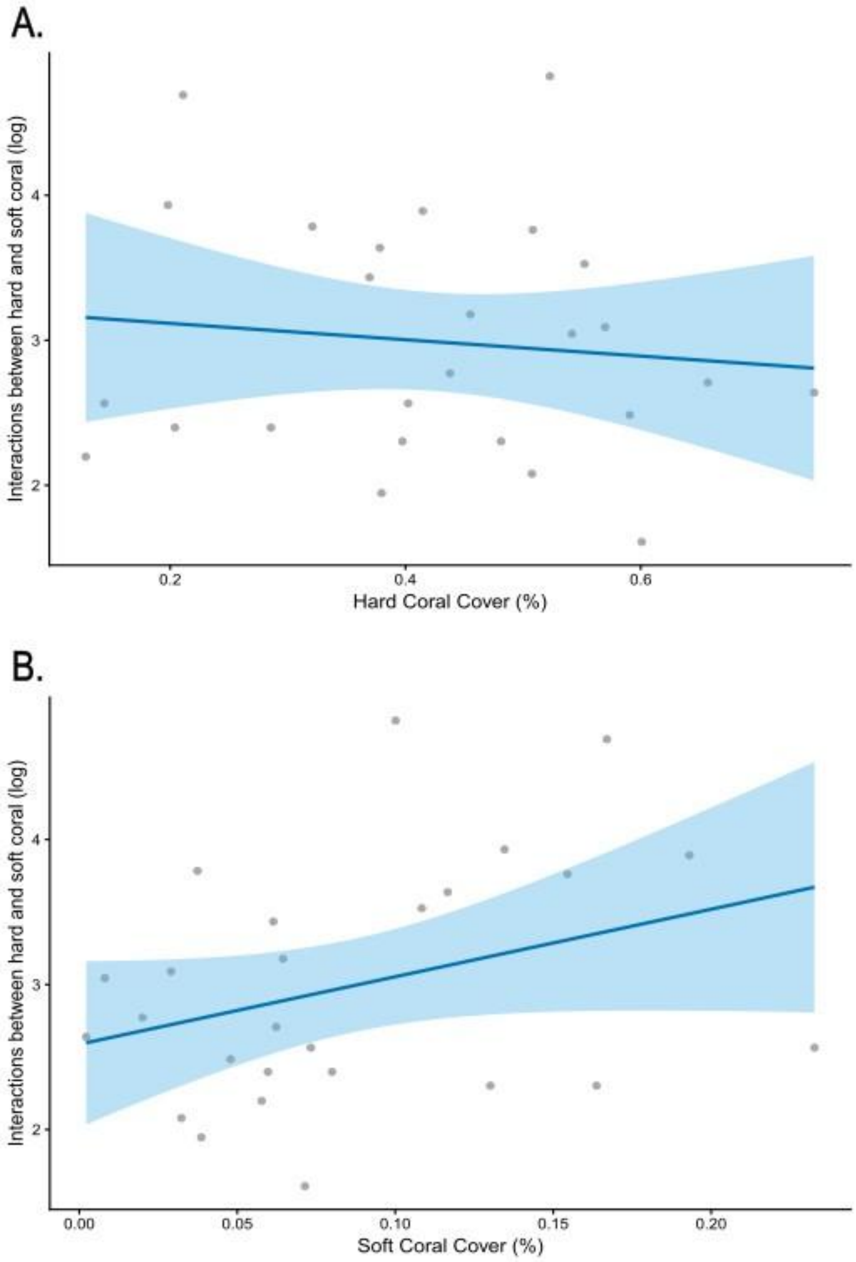

S9: Generalised linear mixed effects model outputs and Type II Wald chisquare tests outputs for assessing how hard-soft coral interactions vary with abiotic and biotic benthic cover

| Data subset | Model selected | ANOVA | | | Parameter | Estimate | SE | z value |
|---|---|---|---|---|---|---|---|---|
| | | Chisq | df | Pr(Chisq) | | | | |
| Hard Coral | log(interactions) ~ hc_cover, family=Gamma() | 0.326 | 1 | 0.568 | Intercept | 0.308*** | 0.049 | 6.327 |
| | | | | | hc_cover | 0.063 | 0.110 | 0.571 |
| Algae | log(interactions) ~ algae_cover, family=Gamma() | 0.582 | 1 | 0.446 | Intercept | 0.350*** | 0.027 | 12.980 |
| | | | | | algae_cover | -0.291 | 0.381 | -0.763 |
| Abiotic | log(interactions) ~ abiotic_cover + (1 \| island), family=Gamma() | 5.564 | 1 | 0.018* | Intercept | 0.290*** | 0.039 | 7.419 |
| | | | | | abiotic_cover | 0.218* | 0.093 | 2.359 |
| Soft coral | log(interactions) ~ sc_cover, family=Gamma() | 3.410 | 1 | 0.065 | Intercept | 0.379*** | 0.031 | 12.408 |
| | | | | | sc_cover | -0.487 | 0.264 | -1.847 |
| Dead coral | log(interactions) ~ poly(dc_cover, 2) + (1 \| island), family=Gamma() | 15.173 | 2 | 0.001*** | Intercept | 0.343*** | 0.029 | 12.050 |
| | | | | | poly(dc_cover, 2)1 | -0.158* | 0.069 | -2.281 |
| | | | | | poly(dc_cover, 2)2 | 0.220** | 0.068 | 3.215 |

Note: * $p < 0.05$; ** $p < 0.01$; *** $p < 0.001$

Table 10: Exact binomial test outcomes. Note: * $p < 0.05$; ** $p < 0.01$; *** $p < 0.001$

| Soft Coral | Successes | Trials | p-value | P(success) | 95% CI |
|---|---|---|---|---|---|
| (a) All hard coral species | | | | | |
| ***All soft corals | 336 | 347 | 2.2e-16 | 0.968 | 0.944-0.984 |
| ****Capnella* | 19 | 19 | 3.815e-06 | 1.000 | 0.824-1.000 |
| ****Conglomeratusclera* | 27 | 28 | 2.161e-07 | 0.964 | 0.817-0.999 |
| ****Lobophytum* | 174 | 182 | 2.2e-16 | 0.956 | 0.815-0.981 |
| ****Sarcophyton* | 56 | 57 | 8.049e-16 | 0.982 | 0.906-0.999 |
| ****Sclerophytum* | 23 | 23 | 2.384e-07 | 1.000 | 0.852-1.000 |
| ****Xenia* | 38 | 39 | 1.455e-10 | 0.974 | 0.865-0.999 |
| (b) *Acropora* | | | | | |
| ***All soft corals | 29 | 32 | 2.556e-06 | 0.906 | 0.750-0.980 |
| *Capnella* | 0 | 0 | N/A | N/A | N/A |
| *Conglomeratusclera* | 1 | 1 | 1.000 | 1.000 | 0.025-1.000 |
| ***Lobophytum* | 12 | 13 | 0.003 | 0.923 | 0.640-0.998 |
| *Sarcophyton* | 2 | 3 | 1.000 | 0.667 | 0.094-0.992 |
| *Sclerophytum* | 2 | 2 | 0.500 | 1.000 | 0.158-1.000 |
| ***Xenia* | 12 | 13 | 0.003 | 0.923 | 0.640-0.998 |
| (c) *Favites* | | | | | |
| ***All soft corals | 65 | 65 | 2.2e-16 | 1.000 | 0.945-1.000 |
| **Capnella* | 7 | 7 | 0.016 | 1.000 | 0.590-1.000 |
| ****Conglomeratusclera* | 13 | 13 | 2.4e-04 | 1.000 | 0.753-1.000 |
| ****Lobophytum* | 27 | 27 | 1.49e-08 | 1.000 | 0.872-1.000 |
| **Sarcophyton* | 7 | 7 | 0.017 | 1.000 | 0.590-1.000 |
| *Sclerophytum* | 3 | 3 | 0.250 | 1.000 | 0.292-1.000 |
| ***Xenia* | 8 | 8 | 0.008 | 1.000 | 0.631-1.000 |
| (d) *Goniastrea* | | | | | |
| ***All soft corals | 30 | 30 | 1.863e-09 | 1.000 | 0.884-1.000 |
| *Capnella* | 0 | 0 | N/A | N/A | N/A |
| *Conglomeratusclera* | 1 | 1 | 1.000 | 1.000 | 0.025-1.000 |
| ****Lobophytum* | 27 | 27 | 1.49e-08 | 1.000 | 0.872-1.000 |
| *Sarcophyton* | 1 | 1 | 1.000 | 1.000 | 0.025-1.000 |
| *Sclerophytum* | 1 | 1 | 1.000 | 1.000 | 0.025-1.000 |
| *Xenia* | 1 | 1 | 1.000 | 1.000 | 0.025-1.000 |
| (e) *Porites* branching | | | | | |
| *All soft corals | 15 | 19 | 0.019 | 0.789 | 0.544-0.939 |
| *Capnella* | 2 | 2 | 0.500 | 1.000 | 0.158-1.000 |
| *Conglomeratusclera* | 1 | 2 | 1.000 | 0.500 | 0.013-0.987 |
| *Lobophytum* | 7 | 10 | 0.344 | 0.700 | 0.348-0.933 |
| *Sarcophyton* | 2 | 2 | 0.500 | 1.000 | 0.158-1.000 |
| *Sclerophytum* | 0 | 0 | N/A | N/A | N/A |
| *Xenia* | 3 | 3 | 0.250 | 1.000 | 0.292-1.000 |
| (f) *Porites* massive | | | | | |
| ***All soft corals | 54 | 55 | 3.109e-15 | 0.982 | 0.903-0.999 |
| ****Capnella* | 3 | 3 | 0.250 | 1.000 | 0.292-1.000 |
| *Conglomeratusclera* | 4 | 4 | 0.125 | 1.000 | 0.398-1.000 |
| ****Lobophytum* | 32 | 33 | 7.916e-09 | 0.970 | 0.842-0.999 |
| *Sarcophyton* | 5 | 5 | 0.063 | 1.000 | 0.478-1.000 |
| ***Sclerophytum* | 9 | 9 | 0.004 | 1.000 | 0.664-1.000 |
| *Xenia* | 1 | 1 | 1.000 | 1.000 | 0.025-1.000 |
